# AlphaFold3 prediction of sweet protein binding to the human sweet taste receptor TAS1R2/TAS1R3

**DOI:** 10.64898/2026.11.27.769765

**Authors:** Tianyi Zhang, Jeremy M. Berg

**Affiliations:** Department of Computational and Systems Biology, School of Medicine, University of Pittsburgh, 3396 Fifth Avenue, Pittsburgh, PA 15213, USA

## Abstract

The extraction of meaningful information about functional macromolecular complexes from three-dimensional structure predictions represents a great opportunity and a challenge. Sweet proteins activate the human sweet taste receptor TAS1R2/TAS1R3 at nanomolar concentrations. No structure of a complex between a sweet protein and a receptor has been determined, and only limited information is available, from receptor and ligand mutagenesis. We asked whether co-folding prediction could locate the relevant interfaces, using AlphaFold3 to predict complexes of the full-length heterodimer with nineteen ligands at three independent seeds each, giving 285 models. Fifteen of the ligands have no reported sweet taste activity at this receptor and serve as controls. For the sweet protein monellin, the predicted complex structures were quite similar to one another, and the predicted interfaces were consistent with extant mutagenesis data. This consistency did not occur when TAS1R2 was replaced by TAS1R1, corresponding to the umami receptor. Two other sweet proteins, thaumatin and brazzein, did not yield consistent predicted structures and the characteristics of the family of predicted structures were not substantially different from those for the control proteins. Taken together, these results suggest that the predicted structures of the monellin-sweet receptor complex may be sufficiently close to reality to serve as the basis for further analysis and experimental design whereas the structures of the other complexes and the features that distinguish sweet from non-sweet proteins remain elusive through these methods.

## Introduction

High intake of sugars is associated with obesity, type 2 diabetes and dental caries [1]. Non-sugar small molecule sweeteners play a role, but a WHO guideline advises against their use for weight control and notes possible adverse effects of long-term use [2]. Interest has therefore turned to sweet proteins, which elicit sweetness at concentrations low enough that their caloric contribution is negligible and which are digested as ordinary protein [3,4].

A small number of plant proteins account for this activity, among them monellin, thaumatin, and brazzein [3]. Each elicits an intense sweet taste in humans at molar concentrations several orders of magnitude below those required for sucrose [3]. The three share no common fold and no detectable sequence similarity, and none resembles the small molecule sweeteners [5,6]. How a large, folded protein activates a receptor evolved to detect small sugars has not been established. The absence of a structural account limits attempts to engineer sweet proteins rationally.

Sweet taste is transduced by TAS1R2/TAS1R3, an obligate heterodimer of the class C G protein-coupled receptor family [7,8]. Each subunit comprises a large extracellular Venus flytrap domain (VFT), a cysteine-rich domain (CRD) that connects it to the membrane, and a seven-transmembrane domain [9]. Cryo-electron microscopy structures of the human receptor place small sweeteners in a cleft within the TAS1R2 VFT [10–12]. That cleft cannot accommodate a folded protein of 50 to 200 residues, so sweet proteins must act at a site on the receptor surface rather than within it.

Chimeric-receptor and mutagenesis experiments implicate both subunits, with the strongest constraints on TAS1R3. Jiang and colleagues showed that the cysteine-rich region of TAS1R3 determines responsiveness to sweet proteins, and localized the effect to residues 536 to 545 [13]. Within that segment, A537 and F540 distinguish the responsive human receptor from the unresponsive mouse receptor [13]. Ohta and colleagues established independently that the human TAS1R3 CRD is necessary for the response to thaumatin, since replacing it with the near-identical mouse CRD abolishes activity [14]. A later study identified five residues within that domain as involved in the thaumatin response [15]. The TAS1R2 subunit is also required, although its contribution is less sharply defined. Mutations across both subunits alter the brazzein response, and the pattern led Assadi-Porter and colleagues to describe brazzein binding as multi-point and distributed rather than localized to a single epitope [16].

The wedge model offers a general account of these observations [5,6]. A sweet protein binds the outer face of the receptor and stabilizes an active conformation without entering any orthosteric site. Specificity may come from electrostatic complementarity between a predominantly negative receptor cavity and the predominantly positive ligand surfaces [5,6]. In the docking calculations that led to the model, the preferred complexes bridged the two subunits and inserted residues into the cleft between them [5]. Both the TAS1R3 CRD and the TAS1R2 surface therefore fall within one binding mode. What the model does not specify is where on that surface any particular protein binds. The mutagenesis above indicates that the answer differs between proteins, since monellin requires the extracellular region of human TAS1R2 whereas brazzein requires human TAS1R3 [13]. No experimental structure of a sweet protein bound to TAS1R2/TAS1R3 has been reported, and the cryo-electron microscopy structures resolve the heterodimer in apo and small-molecule-bound states only [10–12]. The model has therefore not been tested against a bound complex.

Co-folding methods offer a route to the missing structural information. AlphaFold3 and related methods predict protein-protein complexes directly from sequence [17,18], and co-folding has already been used to prioritize protein binders designed against the TAS1R2 extracellular domain, although those designs await experimental test [19]. Interpreting the output is harder than generating it, because these models return a complex for every input pair, including pairs that do not interact. Evaluations on complexes for which binding is independently known report appreciable false-positive rates for interface prediction [20,21]. Confidence metrics afford only partial protection, since the interface predicted TM-score is computed across all interfaces present in the submitted complex [18]. For a small ligand paired with a large obligate heterodimer, the global value is dominated by the constitutive receptor interface.

Sampling introduces a further difficulty, because the five diffusion samples returned from a single random seed share a trajectory and under-represent the range of poses the model produces, whereas repeated sampling yields substantially greater structural diversity [22]. One limitation is intrinsic rather than procedural, since a single static structure does not represent the conformational ensembles through which class C receptors signal [23,24]. A prediction that a sweet protein contacts the TAS1R3 CRD is therefore informative only if the same procedure can be shown not to produce that result for proteins that are not known to be sweet.

In our analysis, nineteen proteins were co-folded with the full-length human TAS1R2/TAS1R3 heterodimer under a uniform protocol. The set comprises three sweet proteins (single-chain monellin, thaumatin and brazzein), one taste-modifying peptide that suppresses sweet responses in rodents (gurmarin) [25], and fifteen small, structurally diverse proteins with no reported sweet taste. Every complex was sampled across three independent random seeds. We then asked whether any measure computable from the predictions separates the sweet proteins from the controls. The measures tested were proximity to the mutagenesis-defined TAS1R3 segment, bridging geometry across both subunits, agreement of the predicted pose across seeds, interface confidence, and displacement of the receptor toward its ligand-bound conformation. No measure separates them, yet one ligand (monellin) gives a reproducible pose at the site independent mutagenesis identifies, and that pose depends on the presence of TAS1R2. Per-model values, per-residue contact frequencies and the submitted sequences are provided as Supplementary Data 1 to 3.

## Results

### AlphaFold3 reproduces the receptor framework but not at side-chain resolution

Before interpreting any ligand pose, we assessed how accurately AlphaFold3 reconstructs the receptor itself. Predicted TAS1R2/TAS1R3 heterodimers (Fig. 1b) were compared with the experimental cryo-electron microscopy structures 9UT8 and 9UTB (Fig. 1a) [10], restricted to the receptor cores after removal of the fluorescent-protein fusions and engineered termini (Methods). The two experimental structures differ principally in the closure of the TAS1R2 Venus flytrap module around sucralose (Fig. 1c).

**Fig. 1.**
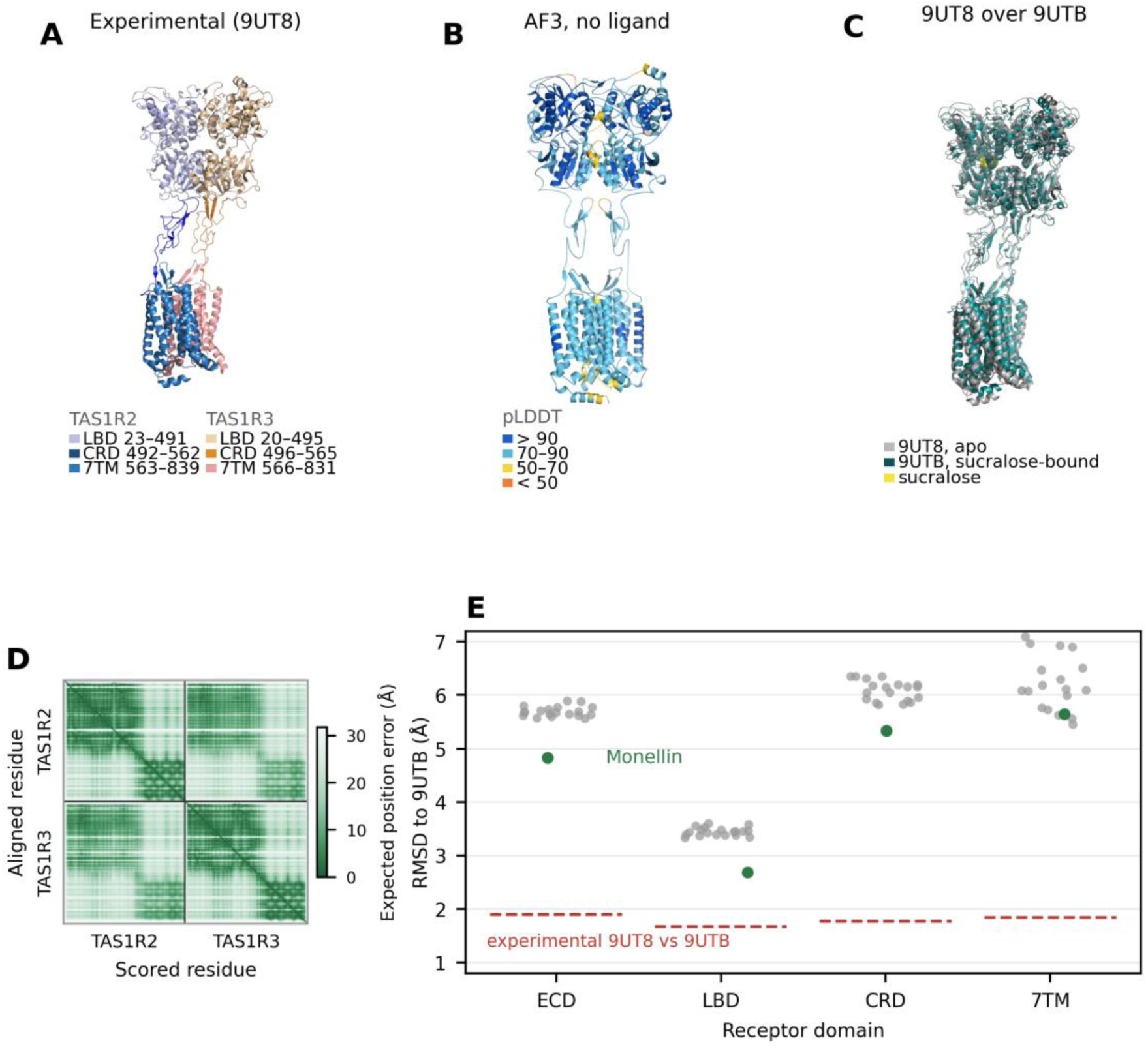
| AlphaFold3 reproduces the receptor framework but not its ligand-bound conformation. **a**, Cryo-electron microscopy structure of the human TAS1R2–TAS1R3 heterodimer in the apo state (PDB 9UT8), colored by subunit and domain. **b**, AlphaFold3 prediction of the same heterodimer with no ligand, colored by pLDDT. **c**, The two experimental structures superposed, apo (grey) over sucralose-bound (teal), with sucralose in yellow. **d**, Predicted aligned error for the ligand-free prediction; the off-diagonal blocks report the confidence with which the two subunits are placed relative to one another. **e**, Cα root-mean-square deviation of each predicted complex to the sucralose-bound structure, by receptor domain. Each point is one ligand, averaged over its 15 models, with the receptor predicted alone included as a twentieth point; monellin is shown in green. Red dashed lines give the deviation between the two experimental structures, measured the same way, and so mark the difference that would have to be resolved to assign an activation state. ECD, extracellular domain; LBD, ligand-binding domain; CRD, cysteine-rich domain; 7TM, seven-transmembrane domain.

The predicted heterodimer reproduces the overall architecture of the experimental structures, but not in all details. Across all 285 models the Cα deviation from the sucralose-bound structure is 5.65 ± 0.38 Å for the extracellular domain and 6.20 ± 0.86 Å for the transmembrane region, with the ligand-binding domain closest at 3.41 ± 0.25 Å (Fig. 1e). The two experimental structures differ from one another by 1.90 Å across the extracellular domain and 1.84 Å across the transmembrane region, measured the same way. Every prediction therefore sits about three times further from either structure than the two structures sit from each other. Per-residue predicted aligned error is low within each domain and elevated between the extracellular and transmembrane regions of both subunits (Fig. 1d), so the relative orientation of the domains is less well determined than their internal structure.

This accuracy places the TAS1R3 cysteine-rich domain in approximately the correct position relative to TAS1R2, which is what assigning ligand contacts to particular receptor residues requires. It does not support claims about the geometry of individual side-chain interactions, and the analysis is restricted accordingly.

### Only monellin perturbs the extracellular domains beyond the run-to-run baseline

If sweet proteins act by stabilizing an active receptor conformation, a ligand might be expected to shift the predicted receptor structure away from the unliganded form. We tested this by predicting the receptor alone under the same protocol and comparing domain-wise Cα deviations between liganded and unliganded models (Fig. 2c). Independent predictions of the apo receptor, differing only in random seed, deviate by 1.09 ± 0.19 Å across the extracellular domain and 0.64 ± 0.17 Å across the transmembrane region, which sets the run-to-run variation of the method.

**Fig. 2.**
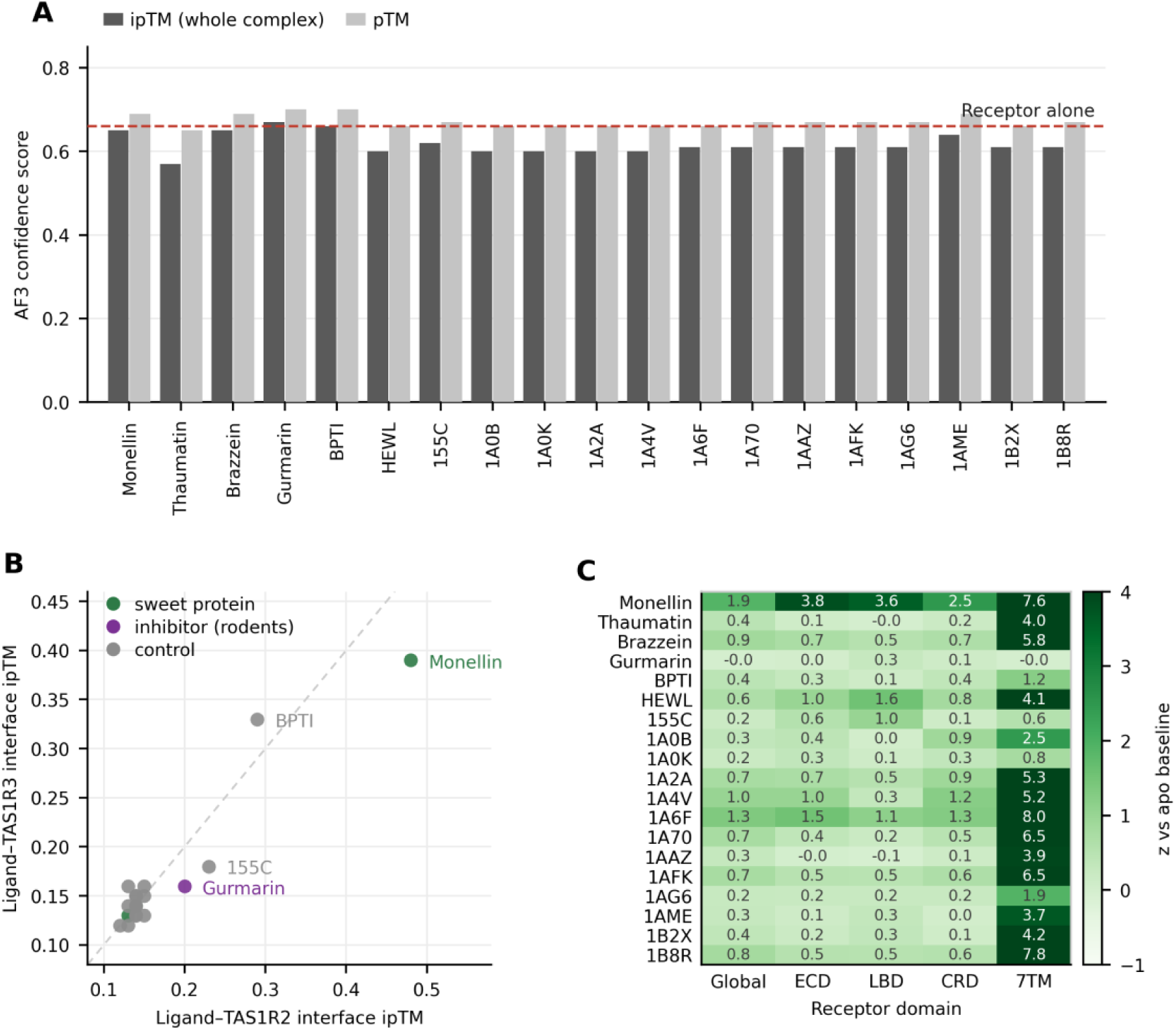
| Confidence scores do not separate the ligands, and only monellin perturbs the extracellular domains. **a**, Interface predicted TM-score (ipTM) and predicted TM-score (pTM) for the whole complex, by ligand. The dashed line gives the median ipTM of the receptor predicted alone. **b**, Interface ipTM of the ligand chain against each subunit, plotted as the median over 15 models. The diagonal marks equal confidence against the two subunits. **c**, Perturbation of the receptor by each ligand, expressed as the number of standard deviations by which the mean pairwise Cα deviation exceeds that measured among models of the ligand-free receptor. Values summarize 15 models per ligand and 105 pairs for the ligand-free baseline.

Measured against that baseline, eighteen of the nineteen ligands fall within two standard deviations in all three extracellular domains. Monellin is the exception, exceeding it in each: 3.8 standard deviations across the extracellular domain, 3.6 across the ligand-binding domain and 2.5 across the cysteine-rich domain. No other ligand reaches 1.6 in any of the three. The effect is therefore not a property of sweet proteins as a class, since thaumatin and brazzein are indistinguishable from the controls. What singles monellin out here is a measure computed on the receptor rather than on the ligand.

Interface pTM does not separate the ligands. The global value is dominated by the constitutive TAS1R2–TAS1R3 interface rather than by the ligand (Fig. 2a), and resolved by subunit every ligand but monellin sits within 0.05 of the diagonal, with monellin toward TAS1R2 (Fig. 2b). Measurements on the transmembrane region are not interpretable here, since the prediction includes no lipid bilayer, so the analysis that follows is confined to the extracellular domains.

### An unbiased contact scan recovers the mutagenesis-defined segment for monellin alone

To avoid presupposing the binding site, we enumerated all ligand-receptor contacts within 4 Å without reference to the mutagenesis data, scanning every residue of both subunits, and computed the frequency with which each receptor residue is contacted across all models of a given ligand (Fig. 4d).

For monellin, contact frequency is sharply concentrated. TAS1R3 residues 536, 537, 539 and 540 are contacted in 93%, 93%, 80% and 93% of models respectively, and all four fall inside the segment identified by chimeric-receptor mutagenesis as determining sweet protein responsiveness [13] (Fig. 3a, b). An unbiased structural scan and an independent functional experiment therefore converge on the same four positions, and they do so only for monellin.

**Fig. 3.**
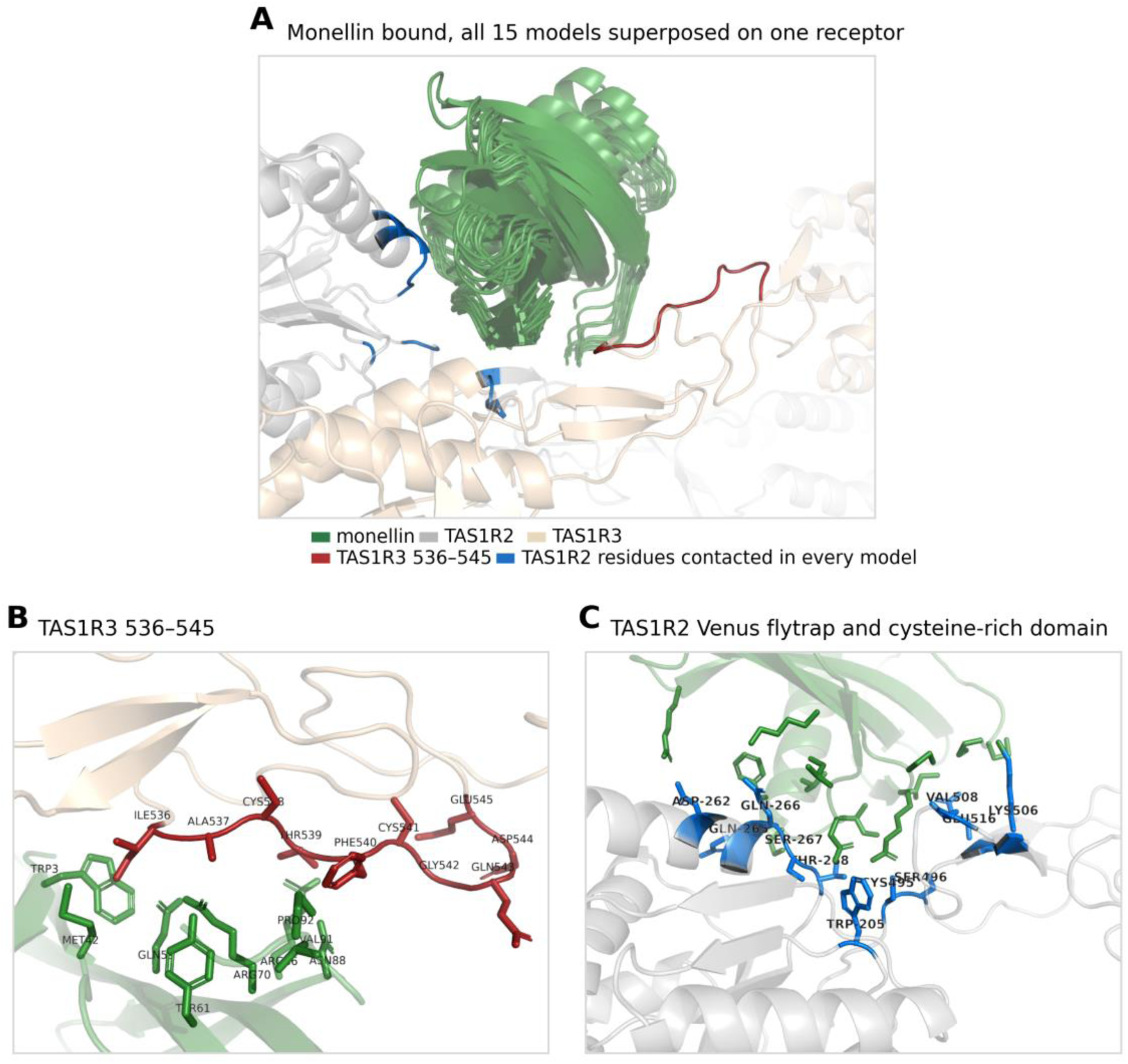
| The predicted monellin interface spans both subunits. **a**, All 15 monellin models superposed on the receptor of a single reference model, so that the spread between ligand copies reports pose variation rather than receptor variation. TAS1R3 residues 536–545 are in red and the TAS1R2 residues contacted in every model are in blue, marking the regions shown in **b** and **c**. **b**, The predicted contact with TAS1R3 536–545, shown for one model, with side chains shown for the segment and for the monellin residues facing it. **c**, The predicted contact with TAS1R2, comprising residues in the Venus flytrap module and in the cysteine-rich domain. Monellin is in green throughout; receptor subunits are shown as transparent cartoon. Contacts are reported at residue level; the accuracy of the receptor model does not support interpretation of side-chain geometry (Methods).

For the remaining eighteen proteins, no receptor residue is contacted at comparable frequency, and the contact distributions are broad. Two regions recur among the controls without corresponding to any known functional site: TAS1R3 residues 261–267, contacted in 87% of 1A0B models, 80% of 1AAZ, 60% of 1AFK, 47% of 1A6F and 40% of 1A70; and TAS1R2 residues 529–531, contacted in 93% of 1A0B models, 80% of 1AAZ, 67% of 1A6F and 1AFK, and 40% of 1B2X (Extended Data Fig. 1c). We refer to these as decoy sites, since they attract predicted ligands repeatedly across unrelated proteins and would generate false positives in any screen that scored contact frequency alone. Their numbering also illustrates why the subunit must be named: TAS1R3 261–267 is occupied only by controls, whereas TAS1R2 262–270 forms part of the monellin interface, five of its residues being contacted in every monellin model.

### Proximity to the mutagenesis-defined segment occurs at a high background rate

We next measured, for every model, the minimum heavy-atom distance between the ligand and TAS1R3 residues 536–545 and scored a model as proximal at a cutoff of 10 Å (Fig. 4a).

**Fig. 4.**
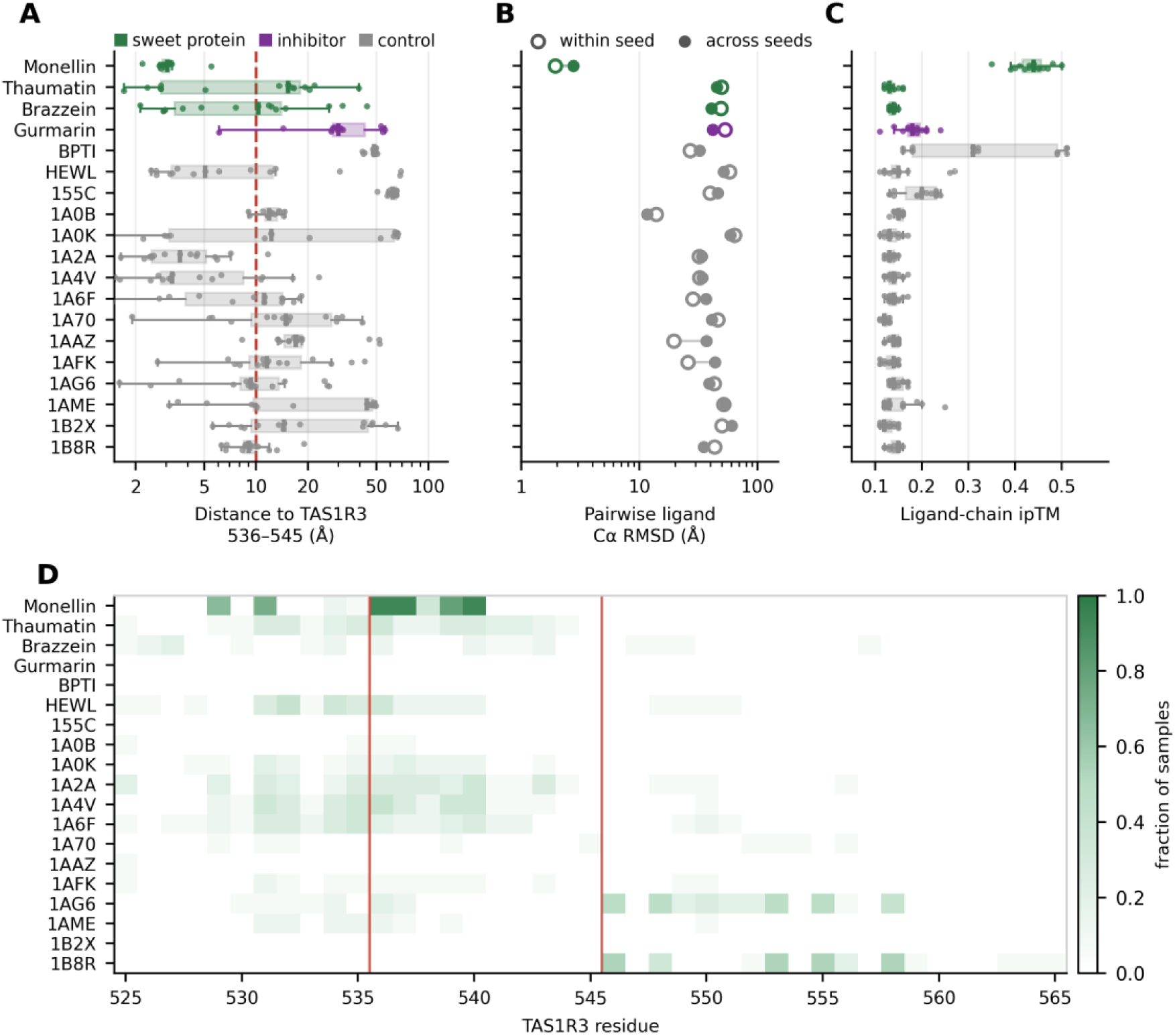
| Proximity to the mutagenesis-defined site occurs as often among controls as among sweet proteins, while agreement between seeds separates monellin from every other ligand. **a**, Minimum heavy-atom distance from each ligand to TAS1R3 residues 536–545, one point per model, on a logarithmic axis. The dashed line marks 10 Å, the cutoff at which a model is scored as proximal. Boxes give the interquartile range. Gurmarin, labeled inhibitor, suppresses sweet responses in rodents but not in humans. **b**, Mean pairwise Cα deviation of the ligand after superposition on the receptor, for pairs of models drawn from the same seed (open) and from different seeds (filled). **c**, Interface ipTM of the ligand chain, one point per model. **d**, Fraction of models in which each TAS1R3 residue lies within 4 Å of the ligand; red lines bound residues 536–545. The scan covered all 852 TAS1R3 residues and imposed no window; the range shown is selected for display. All panels summarize 15 models per ligand, 285 in total.

Across all 285 models, 25.6% are proximal by this criterion. Among the fifteen non-sweet controls alone the rate is 21.8%, and several individual controls exceed the sweet proteins. Agkistrotoxin (1A2A), a snake venom phospholipase A2, and human α-lactalbumin (1A4V) are proximal in 11 and 10 of 15 models respectively, against 5 of 15 for thaumatin and 4 of 15 for brazzein. Proximity to the segment therefore carries little information about sweetness, and a single prediction placing a ligand near this site is consistent with chance.

The background rate is stable with respect to sampling depth. Restricting the analysis to the first seed alone gives 25.3%, and extending monellin to five seeds does not change its value: 25 of 25 models proximal at a median distance of 3.06 Å, against 15 of 15 at 3.05 Å with three seeds (Extended Data Fig. 1b).

### Pose reproducibility across seeds separates monellin from every other ligand

For each ligand we superposed all models on their receptor coordinates and computed the RMSD between ligand chains for every pair of models, partitioning the pairs into those drawn from the same seed and those drawn from different seeds (Fig. 4b).

The separation is large. Monellin gives a mean across-seed pairwise ligand RMSD of 2.8 Å, against 1.9 Å within seeds; the two values are close enough that additional seeds introduce essentially no variability beyond that already present within one, and the same face of the protein lies against the same receptor surface in every model. Thaumatin and brazzein give across-seed values of 45 and 41 Å, corresponding to poses distributed over opposite faces of the extracellular region. The remaining ligands fall between these extremes. The most reproducible control, bovine β-lactoglobulin (1A0B), reaches 11.6 Å, four times the monellin value and without any sweet activity.

Within-seed and across-seed values diverge substantially for most ligands, which has a direct methodological consequence. BPTI illustrates it, and its five models from seed 2 lie within 1 Å of one another in their distance to TAS1R2 and would, considered alone, be described as a converged prediction; its across-seed value is 32.4 Å, and in every seed the ligand sits more than 40 Å from the TAS1R3 segment. Ligand-chain interface pTM for the same protein has a median of 0.18, 0.51 and 0.31 on the three seeds, so the seed that places the ligand furthest from the site is also the seed that reports the most confident interface. A single seed, assessed by either geometry or confidence, would have supported the opposite conclusion from the one supported by three.

Ligand-chain interface pTM tracks reproducibility rather than sweetness (Fig. 4c). Monellin spans 0.35 to 0.50 with a median of 0.44, while thaumatin and brazzein lie between 0.12 and 0.16. These values are well below the thresholds conventionally used to call a confident interface, so we use them to rank ligands relative to one another rather than as evidence of binding. The predicted aligned error between the ligand and TAS1R3 shows the same ordering: monellin’s minimum value is about 12 Å, against 23 to 30 Å for every other ligand (Extended Data Fig. 1a).

### Bridging geometry is informative only in combination

A ligand positioned between the two subunits would contact both the TAS1R3 cysteine-rich domain and the TAS1R2 Venus flytrap module (Fig. 5a). We scored each model for contacts with both.

**Fig. 5.**
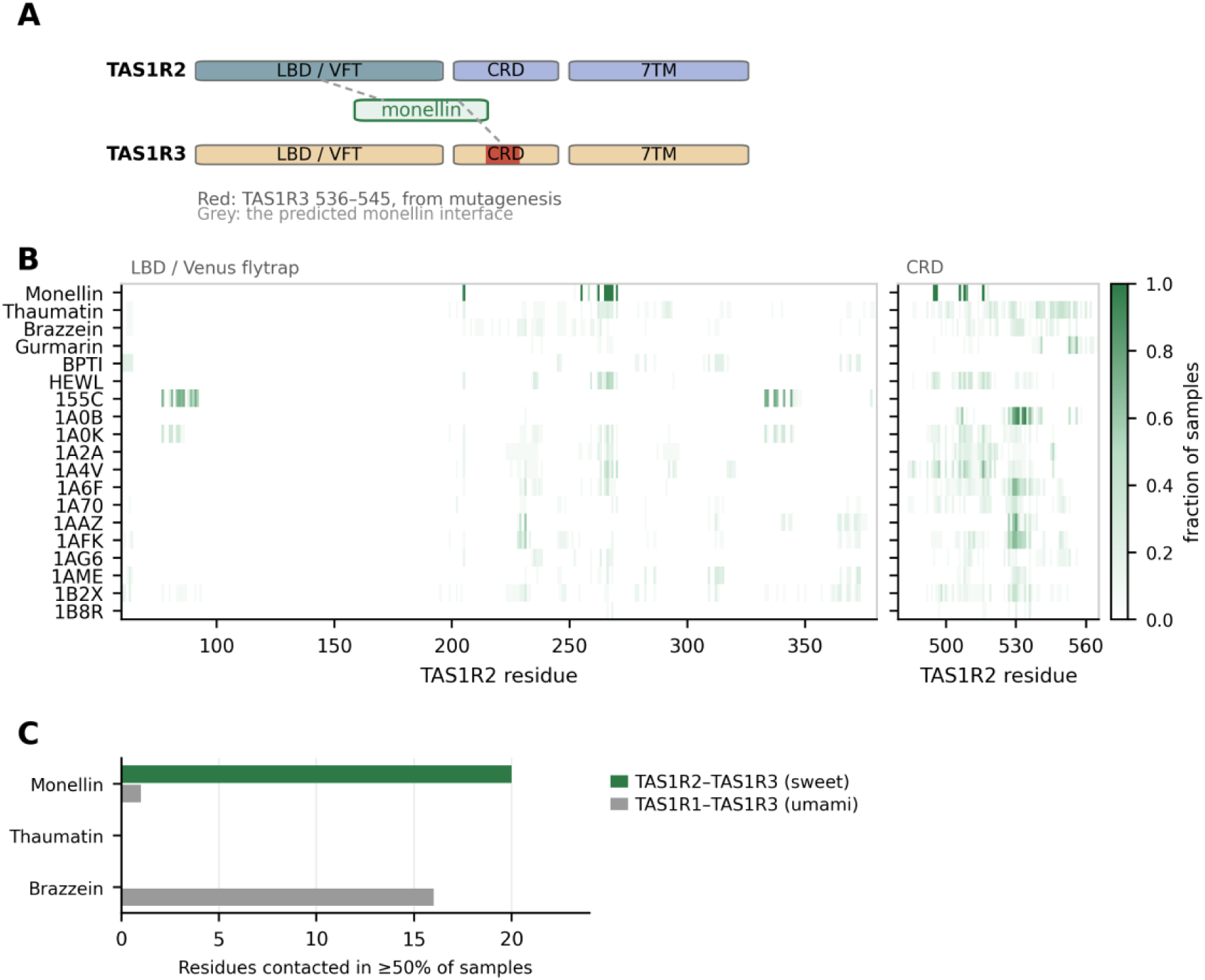
| The predicted interface engages both subunits, and its reproducibility requires TAS1R2. **a**, Domain organization of the heterodimer. Red marks TAS1R3 536–545, the segment identified by chimeric-receptor mutagenesis; grey marks the monellin interface predicted here, which spans both subunits. **b**, Fraction of models in which each TAS1R2 residue is contacted, for the Venus flytrap module and the cysteine-rich domain. Monellin holds eight flytrap residues in at least half of its models; 155C holds fifteen but contacts the TAS1R3 segment in none, which is why neither read-out is used in isolation. **c**, Residues contacted in at least half of models for each sweet protein, predicted against the sweet receptor and against the umami receptor TAS1R1–TAS1R3, in which the same TAS1R3 subunit is paired with a different partner. Brazzein converges on the umami receptor more strongly than on the sweet receptor, but eleven of its sixteen residues lie in the 7TM domains and so at a surface that is lipid-facing in a cell. All panels summarize 15 models per ligand and receptor combination.

Neither contact is selective on its own. The TAS1R2 flytrap is reached in at least half of models by 155C, a de novo designed protein, which holds fifteen residues there and nothing at all in the TAS1R3 segment; the TAS1R3 segment is approached within 10 Å in more models by agkistrotoxin and α-lactalbumin than by thaumatin or brazzein, although none of the four contacts it in half of models. Only monellin satisfies both, holding eight TAS1R2 flytrap residues in at least half of models alongside the TAS1R3 site (Fig. 3c; Fig. 5b). Eleven TAS1R2 residues are contacted in every model, six in the flytrap and five in the cysteine-rich domain, so the predicted interface spans the junction between the two domains. The value of the bridging criterion lies in the conjunction, since the controls that reach one subunit are not the controls that reach the other. The distribution of contact across the receptor regions for the three sweet proteins and gurmarin is given in Table S4.

Although bridging in the strict sense is not selective, the distribution of contact between the two subunits is. For each ligand we divided its share of contact on the TAS1R2 flytrap by its share on the TAS1R3 flytrap. All three sweet proteins direct more contact to the TAS1R2 flytrap, with ratios of 11.6 for monellin, 3.7 for thaumatin and 1.2 for brazzein. The fifteen controls divide evenly, seven favoring TAS1R2 and eight favoring TAS1R3, with a median ratio of 0.80. The ordering within the sweet proteins follows the chimeric-receptor data: monellin, which requires the extracellular region of human TAS1R2, shows the strongest preference, and brazzein, which requires human TAS1R3, the weakest [13]. With three sweet proteins the direction alone is not significant against the observed control rate (binomial p = 0.10).

### Combining the read-outs admits one of nineteen proteins

Taken together, we required a candidate ligand to satisfy three conditions: convergence across independent seeds, contact with TAS1R3 536–545 in at least half of all models, and contact with the TAS1R2 Venus flytrap module in at least half of all models.

Each condition is included because a specific control protein in this set satisfies the other two. Without the convergence requirement, BPTI is admitted on the strength of a single seed. Without the TAS1R3 requirement, 155C is admitted on contacts to TAS1R2 alone. Without the TAS1R2 requirement, α-lactalbumin is admitted. Monellin is the only one of the nineteen proteins that satisfies all three, and it does so in 15 of 15 models at three seeds and 25 of 25 at five.

The exclusion of the controls is not an artefact of modeling them without their cofactors. The three calcium-dependent controls were predicted again with Ca²⁺ present, at two seeds each. None converges in either condition: across-seed pairwise ligand RMSD is 36.7, 37.2 and 40.8 Å with calcium for agkistrotoxin, α-lactalbumin and parvalbumin, against 33.7, 34.2 and 35.0 Å without it. Contact with the TAS1R3 segment is likewise unchanged, with maximum frequencies of 0.30, 0.40 and 0.10 against 0.33, 0.40 and 0.00 in the apo state. Adding the cofactor does not bring any of the three closer to satisfying the criterion (Supplementary Data 4).

### Monellin’s convergence requires TAS1R2

The consistency of the monellin structures could reflect a property of the TAS1R3 subunit, or a general tendency of the method to place small basic proteins in the groove between the two subunits, rather than anything specific to the sweet receptor. We tested this by predicting the three sweet proteins against the umami receptor, the TAS1R1/TAS1R3 heterodimer, at three independent seeds each. TAS1R3 is common to both receptors, so only the partner subunit changes.

Monellin does not converge on the umami receptor. On TAS1R2/TAS1R3 it holds 20 receptor residues in at least half of its models, eleven of them contacted in every model; on TAS1R1/TAS1R3 it holds one, and its highest contact frequency at any residue falls from 1.00 to 0.53 (Fig. 5c). The number of residues contacted at least once rises from 35 to 160, the signature of a pose that varies between models rather than a defined interface. The subunit preference reported above disappears with it: monellin’s TAS1R2 flytrap ratio of 11.6 becomes 0.2 for the corresponding TAS1R1 comparison. The convergence therefore depends on the identity of the partner subunit, although TAS1R3 and the segment monellin contacts are unchanged between the two receptors.

Brazzein behaves differently, and the difference bears on what convergence can be taken to mean. On the umami receptor it holds sixteen residues in at least half of its models, more than it holds on the sweet receptor, where it holds none (Fig. 5c). Eleven of those sixteen lie in the seven-transmembrane domains of the two subunits, a surface embedded in the lipid bilayer in a cell and exposed here only because the prediction contains no membrane. Reproducibility alone therefore does not identify a plausible interface; the site must also be one a soluble ligand could reach.

## Discussion

### Reproducibility is the quantity to read from these predictions

Three measures are commonly used to interpret co-folding predictions: proximity to a known functional site, contact geometry, and interface confidence. None separates this set on its own. Proximity does not, because the extracellular surface is large and the mutagenesis-defined segment occupies a small part of it, so a ligand placed arbitrarily lands within 10 Å of that segment in roughly one prediction in four. Contact geometry does not, because two receptor regions attract unrelated controls repeatedly, and a screen scoring contact alone would return them. Interface confidence does not, for two reasons: the global value is dominated by the constitutive heterodimer interface and is nearly constant across ligands, while the ligand-specific value varies by a factor of three across seeds for the same input sequence. What does separate the set is agreement between independent seeds.

The BPTI result is the clearest demonstration. Considered at one seed, BPTI appears to be a converged prediction with an interface pTM of 0.51; considered across three seeds, its poses are scattered and its ligand sits more than 40 Å from the segment of interest in every seed. Any single-seed study of this system would be at risk of reporting the same kind of artefact, and the practice of generating five diffusion samples from one seed does not protect against it, since those samples share a diffusion trajectory and are not independent.

Reproducibility is necessary but not sufficient, and brazzein on the umami receptor shows why. Its most reproducible pose lies against the transmembrane surface, which the prediction exposes only because no membrane is modeled. A reproducible pose at a site no soluble ligand could reach is still an artefact, so any criterion built on convergence has to constrain where the site may be.

### Convergence singles out monellin

Monellin is the only ligand that places a consistent epitope against TAS1R3 536–545, and it does so in every model generated. Thaumatin and brazzein, which are sweet, produce poses distributed across the extracellular surface. Convergence therefore cannot be a necessary property of sweet proteins. Three further measures single out the same ligand: it is the only one to perturb the extracellular domains beyond the apo baseline, the only one whose interface confidence rises above the rest of the set, and the only one whose predicted aligned error to TAS1R3 falls below 20 Å. These are not independent of one another, since all four derive from the same predicted complexes, but they are computed on different objects, three on the ligand and one on the receptor.

What the convergence does depend on is the identity of the partner subunit. Replacing TAS1R2 with TAS1R1 abolishes it, although TAS1R3 and the segment that monellin contacts are unchanged between the two receptors. The result rules out the simplest alternative explanation, that the method places small basic proteins in the groove between any pair of class C extracellular domains, and it matches the chimeric-receptor finding noted above [13]. It does not establish that the predicted pose is correct, for which an experimental structure would be needed.

The determinants that distinguish these proteins are small. On the receptor side, substituting threonine for A537 abolishes the brazzein response while leaving monellin unaffected, an effect Jiang and colleagues attribute to the size of the alanine side chain [13]; and the human and mouse TAS1R3 cysteine-rich domains are nearly identical, yet exchanging them abolishes the thaumatin response [14]. On the ligand side the scale is the same. The basic residues that determine thaumatin’s sweetness are distributed across one face of the molecule rather than concentrated at a single site [26,27], and within that face the discrimination is finer still: replacing arginine 82 with lysine preserves the positive charge, changes only the shape of the side chain, and raises the sweetness threshold from 45 to 240 nM, whereas the corresponding substitution at lysine 67 restores sweetness completely [27]. Discrimination of this kind operates below 1 Å. Our predicted complexes sit 5 to 6 Å from both experimental structures, so the features that determine which of these proteins is sweet are smaller than the error with which the receptor itself is placed.

Differences in ligand size and alignment depth may also contribute. Monellin is a single-domain protein of around 95 residues, thaumatin is a 207-residue multi-domain protein, and brazzein has few close homologues. Size alone does not account for the pattern, since twelve of the fifteen controls fall within the same range as monellin and none converges, and the most reproducible control is a 125-residue protein. We have not separated the remaining explanations, and doing so would require predictions in which ligand size, alignment depth and fold are varied independently.

### Implications for the wedge model

The predicted monellin epitope lies on the TAS1R3 cysteine-rich domain and contacts the TAS1R2 Venus flytrap module at the same time, which is the arrangement the wedge model proposes: the preferred complexes in the docking calculations that led to the model bridged the two subunits and inserted residues into the cleft between them [5]. Whether such a placement is sufficient for activation cannot be addressed here, since AlphaFold3 does not model the conformational transition through which the receptor signals.

Two further observations bear on the model. Thirteen of the nineteen ligands direct no contact at all into the pocket occupied by sucralose in the small-molecule-bound structure, and the highest share among the remainder is 3.9%, for BPTI; for monellin the share is zero (Supplementary Data 5). This is consistent with the premise that sweet proteins are too large for the orthosteric cleft and must act elsewhere [5,13], although it does not discriminate between sweet proteins and controls, since neither uses it. Separately, the subunit preference reported above places all three sweet proteins on the TAS1R2 side of the receptor, which is where sucralose binds and where the human-specific determinants for monellin map. The wedge model does not specify where on the outer surface a given protein binds, and the chimeric-receptor data indicate that the answer differs between proteins; our observations are consistent with a shared mode of interaction realized through a different surface on each ligand, but with three sweet proteins we cannot test that directly.

What these predictions say about sweetness itself is narrow, and worth separating from what they say about the method. The one biological claim they support is that monellin’s epitope on the human receptor spans the TAS1R3 cysteine-rich domain and the TAS1R2 flytrap, which agrees with chimeric-receptor mutagenesis obtained by an independent route [13]. They do not explain why monellin, thaumatin and brazzein are all sweet, since two of the three produce no interpretable pose, and they say nothing about activation, since the cryo-electron microscopy structures resolve the receptor in apo and small-molecule-bound states and the prediction reproduces neither [10–12]. The observation that no ligand in the set occupies the sucralose pocket is consistent with the long-standing proposal that this receptor carries several ligand-binding sites rather than one [9], but our data cannot show that a sweet protein uses any of them productively. A prediction locates a surface; whether that surface transmits a signal is a question for mutagenesis and functional assay, not for co-folding.

### A criterion for evaluating designed ligands

The requirements set out in the Results are proposed as a screening criterion for candidate sweet protein designs evaluated by co-folding: a candidate should be placed reproducibly across independent seeds, at a site defined by independent functional experiment, on a surface a soluble ligand could reach. The need is not hypothetical, since de novo binders for the TAS1R2 extracellular domain have recently been designed and evaluated by co-folding, molecular mechanics energies and molecular dynamics, and prioritized for synthesis on that basis [19]. No protein known not to bind the receptor was passed through the same pipeline, so the reported confidence and interaction profiles cannot be compared against the rate at which an arbitrary protein would produce them. Our background rate of one prediction in four reaching the mutagenesis-defined segment, and the convergence of a control protein to 11.6 Å without any sweet activity, indicate how large that rate can be.

The criterion does not select for sweetness, and no design produced by it has been synthesized or tested. Its thresholds are taken from the single ligand in this set that satisfies them, so it rests on one example, and two proteins that are known to be sweet fail it. For design triage the asymmetry works in the right direction, since candidates are generated in large numbers and discarding a good one costs less than synthesizing a protein that does not bind. We cannot tell which proteins taste sweet from this.

The decoy sites identified in the contact scan have practical value for the same purpose. A candidate that converges on TAS1R3 261–267 or TAS1R2 529–531 is converging where unrelated control proteins also converge, and that coincidence is reason to treat the prediction with suspicion rather than as evidence of binding.

### Limitations

Six controls are cofactor-dependent and were modeled without any added ligands, which may present surfaces more adhesive than their native forms. For the three calcium-dependent ones this made no difference to the outcome; the three requiring heme, iron–sulfur or copper were not tested.

The positive class is three proteins, of which one converges. No classification statistic is reported, since three positives cannot support one and a balanced active-to-decoy ratio would overstate the discrimination achievable in a realistic screen. Differences between ligands are reported without statistical testing, and the criterion’s thresholds come from a single converged example.

The receptor was modeled without membrane, lipid or glycosylation, and no measurement depending on the transmembrane region should be read as meaningful.

AlphaFold3 returns one ranked conformation rather than an ensemble, so it cannot represent the transition sweet proteins are thought to stabilize. No experimental structure of a bound complex exists, so the agreement with chimeric-receptor mutagenesis reported for monellin is the closest available validation.

## Methods

### Receptor construct and reference structures

The human sweet taste receptor was modeled as the TAS1R2/TAS1R3 heterodimer using the full-length sequences from UniProt Q8TE23 (TAS1R2) and Q7RTX0 (TAS1R3). Both chains were submitted in full, residues 1–839 of TAS1R2 and 1–852 of TAS1R3, including the predicted signal peptides; no trimming was applied before prediction. No experimental template, membrane or lipid was supplied.

Predicted receptor models were compared with the cryo-electron microscopy structures of the human receptor, PDB entries 9UT8 and 9UTB [10]. Both entries use fluorescent-protein fusion constructs, so comparisons were restricted to the receptor cores: residues 30–843 of chain A (TAS1R2-mScarlet3, excluding the engineered N-terminus 1–29 and the mScarlet3 fusion 844–1078) and residues 29–860 of chain B (TAS1R3-mNeonGreen, excluding the engineered N-terminus 1–28 and the mNeonGreen fusion 861–1130). These cores correspond residue-for-residue to the submitted sequences.

### Ligand selection and sequence verification

Nineteen proteins were tested in three categories: three sweet proteins (single-chain monellin, thaumatin and brazzein), one taste-modifying protein with reported activity at the rodent but not the human receptor (gurmarin), and fifteen small, structurally diverse proteins with no reported sweet activity, drawn from the Protein Data Bank [28] and used as negative controls. The control set is listed with PDB identifiers, UniProt accessions and residue ranges in Table S2.

Hen egg-white lysozyme and bovine pancreatic trypsin inhibitor serve as reference controls. Both are small, exhaustively characterized and disulfide-stabilized, and both are reproduced by AlphaFold3 to within 0.3 Å of their experimental structures (Table S3), so fold-prediction quality is not a confounding variable for either and their behavior in the complex reflects the interface rather than the component. Lysozyme has been reported to taste sweet at high concentrations [29]; it is treated here as a negative control because no agonist activity at the human TAS1R2/TAS1R3 receptor has been reported for it.

All ligands were submitted as the mature, wild-type chain. Every sequence was verified residue by residue against the database entry from which it was taken, since Protein Data Bank entries frequently deposit engineered variants. The sequences used are given in Table S2.

Cofactors were not modeled. Six control proteins are cofactor-dependent (cytochrome c550, heme c; agkistrotoxin and α-lactalbumin, Ca²⁺; ferredoxin I, [2Fe-2S]; plastocyanin, Cu; parvalbumin, two Ca²⁺) and were modeled in the apo state, as were all other ligands, so that the treatment of the control set was uniform. To test whether this omission affects the result, the three calcium-dependent proteins were additionally predicted with Ca²⁺ present, at two seeds each, using one ion for agkistrotoxin and α-lactalbumin and two for the EF-hand sites of parvalbumin.

### AlphaFold3 predictions

Complexes were predicted with AlphaFold3 [17] via the AlphaFold Server (https://alphafoldserver.com), accessed January to October 2026, with default multiple sequence alignment generation and no structural templates supplied. Each job comprised the two receptor chains and one ligand chain and returned five diffusion samples, following the protocol of the AlphaFold3 authors. Because the server returns identical output for identical input at a fixed seed, the five samples from one job share a diffusion trajectory; independent sampling requires separate jobs at different seeds. Each of the nineteen complexes was submitted at three seeds, giving 15 models per ligand and 285 models in total. Monellin was submitted at five seeds rather than three; the two additional seeds are used only in Extended Data Fig. 1b, as a test of sampling depth, and every comparison between ligands uses the first three seeds for all nineteen. The receptor alone was predicted under the same protocol to provide an unliganded reference.

### Structural alignment and domain analysis

Receptor comparisons were performed on receptor coordinates alone, with ligand chains removed. Because the receptor chains were submitted at full length, the predicted models include the signal peptides, which emerge as disordered low-confidence tails. Per-residue pLDDT confirmed that low-confidence regions are confined to the termini while the Venus flytrap, cysteine-rich and transmembrane domains remain compact. These terminal segments were therefore excluded after prediction and before alignment, since they inflate global RMSD without reflecting domain-level differences: residues 1–22 of TAS1R2, and residues 1–19 and 832–852 of TAS1R3. All other residues were retained, including the inter-domain linkers.

Chains were divided into domains using boundaries defined from structural inspection, the cysteine-rich sequence region, and the predicted start of the transmembrane bundle. For TAS1R2: VFT 23–491, CRD 492–562, transmembrane 563–839. For TAS1R3: VFT 20–495, CRD 496–565, transmembrane 566–831. The extracellular domain comprises the VFT and CRD together. Comparisons with the experimental structures use the same boundaries, restricted to the residues resolved in those structures: 26–833 of TAS1R2 and 23–824 of TAS1R3. Whole-receptor and domain-wise superpositions were computed by Kabsch superposition over the Cα atoms present in both structures and are reported as Cα root-mean-square deviation. Comparisons between independent predictions of the apo receptor provided the baseline against which ligand-associated differences were assessed.

### Interface contact analysis

Interface residues were defined as any residue with a heavy atom within 4 Å of a heavy atom of the ligand, stricter than the 5 Å heavy-atom criterion DockQ applies to interfacial contacts [30]. All 839 residues of TAS1R2 and 852 of TAS1R3 were scanned. Contacts were enumerated across the whole receptor without reference to any prior hypothesis, and per-residue contact frequencies across all models of a given ligand were used to identify consensus epitopes. The analysis was narrowed to the mutagenesis-defined region only after this scan.

The TAS1R3 segment of interest was defined as residues 536–545, taken from chimeric-receptor mutagenesis [13] rather than from any prediction made here. Proximity was measured per model as the minimum heavy-atom distance between the ligand and any residue in this segment, and a model was scored as proximal at a cutoff of 10 Å, the relaxed distance DockQ uses to define interface residues [30]. The proximity measure therefore reports whether a ligand is placed in the neighborhood of the segment rather than whether it touches it. Per-ligand values are reported as the mean and standard deviation across all models together with the count of proximal models. Decoy sites were defined as receptor regions, outside the mutagenesis-defined TAS1R3 segment, contacted in at least 40% of models by three or more unrelated control proteins.

### Umami receptor control

To test whether the predicted monellin interface depends on TAS1R2 or on TAS1R3 alone, the three sweet proteins were additionally predicted against the umami receptor, the TAS1R1/TAS1R3 heterodimer, using the full-length UniProt sequence Q7RTX1 for TAS1R1 (residues 1–841) and the same TAS1R3 sequence as above. TAS1R3 is common to both receptors, so only the partner subunit differs. Each complex was submitted at three seeds under the protocol described above, giving 15 models per ligand. These predictions were analyzed by contact frequency alone, on the same 4 Å heavy-atom definition; pose reproducibility and interface confidence were not computed for them, and they are excluded from the pooled comparison.

### Pose reproducibility

All models of a given ligand were superposed on their receptor coordinates, and the RMSD between ligand chains was computed for every pair of models. Pairwise values were partitioned into within-seed pairs, which share a diffusion trajectory, and across-seed pairs, which represent independent sampling. Reported values are across-seed unless stated otherwise.

### Combined criterion

Three per-ligand criteria were evaluated, each assessed over all fifteen models of a ligand. Reproducibility requires convergence of the ligand pose across independent seeds, assessed as the across-seed pairwise ligand RMSD. TAS1R3 engagement requires at least one heavy-atom contact within 4 Å of TAS1R3 residues 536–545 in at least 50% of models. TAS1R2 engagement requires contact with the TAS1R2 Venus flytrap domain in at least 50% of models. The target residues within the TAS1R3 segment derive from published mutagenesis [13] rather than from any prediction made here.

### Prediction confidence metrics

For every model, pTM, interface pTM, chain-pair interface pTM, chain-pair predicted aligned error and the AlphaFold ranking score were taken from the per-model summary confidence files. The global interface pTM reported for each job is not used as a measure of ligand binding, because the complex contains an obligate heterodimer and the global value is dominated by the constitutive TAS1R2–TAS1R3 interface. Values reported throughout are the chain-pair interface pTM between the ligand chain and the receptor chains, which differs from the global value shown in the AlphaFold Server interface.

### Background rate and statistical treatment

The control background rate is the proportion of models meeting a given criterion, pooled across the fifteen non-sweet proteins and all three seeds, giving 225 models; the full set of nineteen ligands comprises 285 models. The unit of observation is the model. Per-protein proportions are reported alongside the pooled figure. No classification statistic was computed: with three sweet proteins the positive class is too small to support one, and a balanced active-to-decoy ratio would overstate the discrimination achievable in a realistic screen. Differences between ligands are reported as distributions with stated n.

### Software

Structures were predicted with AlphaFold3 via the AlphaFold Server. Analysis was performed in Python 3.12.3 with NumPy 2.5.2, and figures were prepared with Matplotlib 3.11.1. Molecular images were rendered in PyMOL 3.1.6.1.

## Supporting information

Supplementary_information_summary

Supplementary_Data_2_contact_frequency

Supplementary_Data_1_per_sample

Supplementary_Data_4_calcium_control

Supplementary_Data_3_sequences_fasta

Supplementary_Data_5_sucralose_pocket

## Data and code availability

AlphaFold3 input sequences, per-model summary confidence files, and the analysis scripts used to compute contacts, distances and pairwise RMSDs are available at https://doi.org/10.5281/zenodo.24536320. The same record contains predicted coordinates for all 285 models of the sweet receptor complexes, together with the 45 umami receptor models, the 15 ligand-free receptor models, the 30 calcium-containing models and the 10 additional monellin models.

## Acknowledgements

Predictions were generated using the AlphaFold Server, and we thank Google DeepMind for providing public access to AlphaFold3.

## Author contributions

T.Z. and J.M.B. designed the study. T.Z. selected and verified the ligand sequences, generated all AlphaFold3 predictions, wrote the analysis code, performed the structural and statistical analyses, and prepared the figures. J.M.B. supervised the project and contributed to the selection of control proteins. T.Z. wrote the manuscript. Both authors reviewed and approved the final version.

