## Supplementary_information_summary for "AlphaFold3 prediction of sweet protein binding to the human sweet taste receptor TAS1R2/TAS1R3"


#### Contents


Extended Data Fig. 1 **|** Interface confidence, sampling depth, and recurrent non-specific sites

Supplementary Table 1 **|** Per-ligand summary of AlphaFold3 predictions

Supplementary Table 2 **|** Sequences submitted to AlphaFold3

Supplementary Table 3 **|** Accuracy of the predicted ligand folds

Supplementary Table 4 **|** Distribution of predicted receptor contacts


#### Supplementary Data

**Supplementary Data 1 | Per-model geometry and confidence.** One row for each of the 285 models, giving the distance from the ligand to TAS1R3 536–545, the number of TAS1R3 contacts, and every confidence score returned by AlphaFold3 for that model.

**Supplementary Data 2 | Contact frequency.** One row for each receptor residue contacted by any ligand in at least one model, in either subunit, with the fraction of that ligand’s models in which the contact occurs and flags for the regions identified by mutagenesis.

**Supplementary Data 3 | Sequences.** The 22 sequences submitted to AlphaFold3, comprising three receptor subunits and the nineteen ligands, in FASTA format.

**Supplementary Data 4 | Calcium control.** One row for each of the three calcium-binding control proteins with and without the bound ion, giving pose reproducibility within and across seeds, the number of models reaching TAS1R3 536–545, and the highest contact frequency there; 15 models without calcium and 10 with it.

**Supplementary Data 5 | Sucralose pocket.** One row for each of the nineteen ligands, giving the share of its predicted contacts that fall in the pocket occupied by sucralose, the number of pocket residues reached, and the highest contact frequency at any of them.

### Extended Data Figure 1

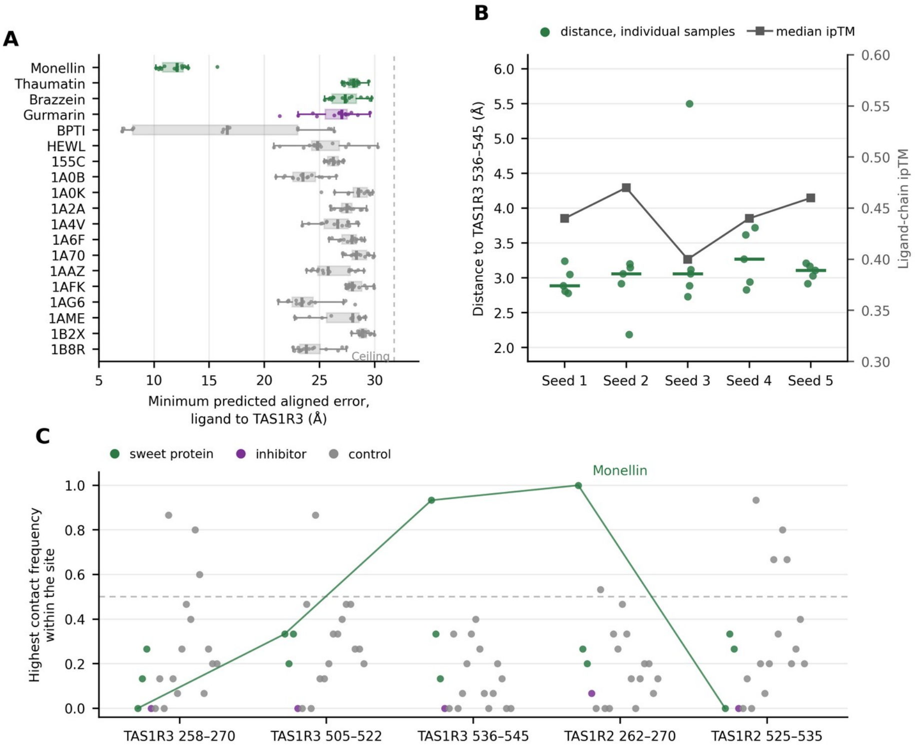


**Extended Data Fig. 1 | Interface confidence, sampling depth, and recurrent non-specific sites.** a, Minimum predicted aligned error between the ligand chain and TAS1R3, one point per model, with boxes giving the interquartile range. The dashed line marks the ceiling of the predicted aligned error scale. b, Monellin predicted at five independent seeds rather than three. Green points give the minimum heavy-atom distance to TAS1R3 536–545 for each of the five diffusion samples per seed, with the median as a bar; grey squares give the median ligand-chain ipTM for that seed, on the right axis. These 25 models are used only here; every comparison between ligands in the main text uses the first three seeds. c, Highest contact frequency reached by each ligand within five receptor regions, with monellin joined by a line. Three of the regions are contacted repeatedly by unrelated controls and correspond to no known functional site; TAS1R3 536–545 and TAS1R2 262–270 are the regions monellin occupies. The dashed line marks half of models. Panels a and c summarize 15 models per ligand.

**Supplementary Table 1 |** Per-ligand summary of AlphaFold3 predictions with the TAS1R2–TAS1R3 heterodimer.

| | | | | *Hotspot contact (Fig. 4A)* | | | *Pose reproducibility (Fig. 4B)* | | *Interface confidence (Fig. 4C)* | | *Contact frequency (Figs 4D, 5)* | | | |
|---|---|---|---|---|---|---|---|---|---|---|---|---|---|---|
| **Ligand** | **Source** | **Res.** | **Class** | **Median distance (Å)** | **IQR (Å)** | **n < 10 Å** | **Within seed (Å)** | **Across seeds (Å)** | **Median ipTM** | **Range** | **Res.** | **Max f** | **R3 hot** | **R2 VFT** |
| **Monellin** | **1MOL** | **94** | **sweet** | **3.0** | **2.8–3.1** | **15/15** | **1.9** | **2.8** | **0.44** | **0.35–0.50** | **536** | **0.93** | **4** | **8** |
| Thaumatin | 6E0D | 207 | sweet | 15.3 | 2.8–19.2 | 5/15 | 49.4 | 45.4 | 0.13 | 0.12–0.16 | 536 | 0.33 | 0 | 0 |
| Brazzein | P56552 | 54 | sweet | 10.3 | 3.0–14.8 | 4/15 | 49.0 | 40.6 | 0.14 | 0.13–0.15 | 536 | 0.13 | 0 | 0 |
| Gurmarin | 1GUR | 35 | inhibitor | 30.1 | 27.4–53.2 | 0/15 | 52.9 | 41.6 | 0.18 | 0.11–0.24 | — | 0.00 | 0 | 0 |
| BPTI | P00974 | 58 | control | 48.4 | 47.5–49.5 | 0/15 | 26.9 | 32.4 | 0.31 | 0.16–0.51 | — | 0.00 | 0 | 0 |
| HEWL | 6LYZ | 129 | control | 5.1 | 3.2–13.0 | 8/15 | 57.8 | 51.4 | 0.15 | 0.11–0.27 | 536 | 0.33 | 0 | 1 |
| 155C | 155C | 135 | control | 62.3 | 60.1–64.8 | 0/15 | 39.8 | 45.9 | 0.20 | 0.13–0.24 | — | 0.00 | 0 | 15 |
| 1A0B | 1A0B | 125 | control | 11.9 | 10.9–13.6 | 1/15 | 13.9 | 11.6 | 0.15 | 0.13–0.16 | 536 | 0.07 | 0 | 0 |
| 1A0K | 1A0K | 131 | control | 12.3 | 3.1–63.9 | 4/15 | 63.9 | 59.0 | 0.13 | 0.11–0.17 | 537 | 0.20 | 0 | 0 |
| 1A2A | 1A2A | 122 | control | 3.6 | 2.5–5.8 | 11/15 | 32.0 | 33.7 | 0.13 | 0.12–0.15 | 540 | 0.33 | 0 | 0 |
| 1A4V | 1A4V | 123 | control | 3.3 | 2.7–10.7 | 10/15 | 32.4 | 34.1 | 0.14 | 0.12–0.17 | 536 | 0.40 | 0 | 0 |
| 1A6F | 1A6F | 119 | control | 11.1 | 3.1–14.3 | 5/15 | 28.3 | 36.8 | 0.14 | 0.12–0.17 | 540 | 0.27 | 0 | 0 |
| 1A70 | 1A70 | 97 | control | 14.9 | 7.2–29.3 | 1/15 | 46.1 | 41.1 | 0.12 | 0.11–0.13 | 539 | 0.07 | 0 | 0 |
| 1AAZ | 1AAZ | 87 | control | 17.0 | 13.7–18.4 | 0/15 | 19.6 | 36.8 | 0.14 | 0.12–0.15 | — | 0.00 | 0 | 1 |
| 1AFK | 1AFK | 124 | control | 11.6 | 8.1–21.3 | 2/15 | 25.8 | 43.7 | 0.14 | 0.11–0.15 | 536 | 0.07 | 0 | 1 |
| 1AG6 | 1AG6 | 99 | control | 9.3 | 7.4–14.7 | 3/15 | 42.9 | 38.9 | 0.14 | 0.13–0.17 | 536 | 0.20 | 0 | 0 |
| 1AME | 1AME | 67 | control | 44.0 | 9.4–48.0 | 3/15 | 51.5 | 53.6 | 0.13 | 0.12–0.25 | 536 | 0.13 | 0 | 0 |
| 1B2X | 1B2X | 110 | control | 14.6 | 8.5–46.8 | 1/15 | 49.7 | 60.7 | 0.12 | 0.11–0.15 | — | 0.00 | 0 | 0 |
| 1B8R | 1B8R | 108 | control | 9.1 | 8.3–10.2 | 0/15 | 43.1 | 35.0 | 0.15 | 0.12–0.16 | — | 0.00 | 0 | 0 |

Every ligand was predicted at three independent model seeds, giving 15 diffusion samples each and 285 models in total; all values summarize those 15 samples. Monellin was additionally predicted at two further seeds, reported only in Extended Data Fig. 1b. Source, database entry from which the ligand sequence was taken: PDB codes for structures, UniProt accessions for BPTI (residues 36–93 of P00974) and brazzein. Res., number of residues in the ligand (column 3) or TAS1R3 residue number (column 12). Median distance and IQR, minimum heavy-atom distance between the ligand and TAS1R3 residues 536–545. n < 10 Å, samples with a minimum Cα–Cα distance to the same region below 10 Å. Within seed and across seeds, mean pairwise Cα root-mean-square deviation of the ligand after superposition on the receptor, for sample pairs drawn from the same seed and from different seeds. ipTM, interface predicted TM-score of the ligand chain. Max f, highest fraction of samples in which any single residue in 536–545 lies within 4 Å of the ligand, and the residue at which it occurs. R3 hot, residues in TAS1R3 536–545 contacted in at least half of samples. R2 VFT, residues in the TAS1R2 Venus flytrap module contacted in at least half of samples. Figures in parentheses indicate where each group of columns appears. Green shading, sweet proteins; purple shading, gurmarin, which suppresses sweet responses in rodents but not in humans.

**Supplementary Table 2 |** Sequences submitted to AlphaFold3.

| Chain | Role | Class | Source | Residues | Length (aa) | Seeds |
| --- | --- | --- | --- | ---: | ---: | ---: |
| **TAS1R2** | **receptor subunit** | **receptor** | **Q8TE23** | **1-839** | **839** | **1, 2, 3** |
| **TAS1R3** | **receptor subunit** | **receptor** | **Q7RTX0** | **1-852** | **852** | **1, 2, 3** |
| **TAS1R1** | **receptor subunit** | **receptor** | **Q7RTX1** | **1-841** | **841** | **1, 2, 3** |
| Monellin (single-chain) | ligand | sweet protein | 1MOL | 1-94 | 94 | 1, 2, 3 |
| Thaumatin | ligand | sweet protein | 6E0D | 1-207 | 207 | 1, 2, 3 |
| Brazzein | ligand | sweet protein | P56552 | 1-54 | 54 | 1, 2, 3 |
| Gurmarin | ligand | inhibitor | 1GUR | 1-35 | 35 | 1, 2, 3 |
| BPTI | ligand | control | P00974 | 1-58 | 58 | 1, 2, 3 |
| HEWL | ligand | control | 6LYZ | 1-129 | 129 | 1, 2, 3 |
| 155C | ligand | control | 155C | 1-135 | 135 | 1, 2, 3 |
| 1A0B | ligand | control | 1A0B | 1-125 | 125 | 1, 2, 3 |
| 1A0K | ligand | control | 1A0K | 1-131 | 131 | 1, 2, 3 |
| 1A2A | ligand | control | 1A2A | 1-122 | 122 | 1, 2, 3 |
| 1A4V | ligand | control | 1A4V | 1-123 | 123 | 1, 2, 3 |
| 1A6F | ligand | control | 1A6F | 1-119 | 119 | 1, 2, 3 |
| 1A70 | ligand | control | 1A70 | 1-97 | 97 | 1, 2, 3 |
| 1AAZ | ligand | control | 1AAZ | 1-87 | 87 | 1, 2, 3 |
| 1AFK | ligand | control | 1AFK | 1-124 | 124 | 1, 2, 3 |
| 1AG6 | ligand | control | 1AG6 | 1-99 | 99 | 1, 2, 3 |
| 1AME | ligand | control | 1AME | 1-67 | 67 | 1, 2, 3 |
| 1B2X | ligand | control | 1B2X | 1-110 | 110 | 1, 2, 3 |
| 1B8R | ligand | control | 1B8R | 1-108 | 108 | 1, 2, 3 |

Every prediction used the sequences listed here. Residues, numbering of the submitted chain; the receptor subunits were submitted at full length, including the signal peptide. Superposition and domain analyses used TAS1R2 residues 23–839 and TAS1R3 residues 20–831, as described in Methods. TAS1R1 was submitted only for the umami receptor control, paired with TAS1R3. Seeds, the independent model seeds run for that chain; AlphaFold3 generates five diffusion samples per seed. Monellin was additionally run at seeds 4 and 5, used only in Extended Data Fig. 1b. All ligand sequences were verified residue by residue against the database entry from which they were taken. Grey, receptor subunits; green, sweet proteins; purple, gurmarin.

#### Sequences

Also provided in FASTA format as Supplementary Data 3.

**TAS1R2** receptor subunit, 839 aa

```
MGPRAKTISSLFFLLWVLAEPAENSDFYLPGDYLLGGLFSLHANMKGIVHLNFLQVPMCK
EYEVKVIGYNLMQAMRFAVEEINNDSSLLPGVLLGYEIVDVCYISNNVQPVLYFLAHEDN
LLPIQEDYSNYISRVVAVIGPDNSESVMTVANFLSLFLLPQITYSAISDELRDKVRFPAL
LRTTPSADHHIEAMVQLMLHFRWNWIIVLVSSDTYGRDNGQLLGERVARRDICIAFQETL
PTLQPNQNMTSEERQRLVTIVDKLQQSTARVVVVFSPDLTLYHFFNEVLRQNFTGAVWIA
SESWAIDPVLHNLTELRHLGTFLGITIQSVPIPGFSEFREWGPQAGPPPLSRTSQSYTCN
QECDNCLNATLSFNTILRLSGERVVYSVYSAVYAVAHALHSLLGCDKSTCTKRVVYPWQL
LEEIWKVNFTLLDHQIFFDPQGDVALHLEIVQWQWDRSQNPFQSVASYYPLQRQLKNIQD
ISWHTINNTIPMSMCSKRCQSGQKKKPVGIHVCCFECIDCLPGTFLNHTEDEYECQACPN
NEWSYQSETSCFKRQLVFLEWHEAPTIAVALLAALGFLSTLAILVIFWRHFQTPIVRSAG
GPMCFLMLTLLLVAYMVVPVYVGPPKVSTCLCRQALFPLCFTICISCIAVRSFQIVCAFK
MASRFPRAYSYWVRYQGPYVSMAFITVLKMVIVVIGMLATGLSPTTRTDPDDPKITIVSC
NPNYRNSLLFNTSLDLLLSVVGFSFAYMGKELPTNYNEAKFITLSMTFYFTSSVSLCTFM
SAYSGVLVTIVDLLVTVLNLLAISLGYFGPKCYMILFYPERNTPAYFNSMIQGYTMRRD
```

**TAS1R3** receptor subunit, 852 aa

```
MLGPAVLGLSLWALLHPGTGAPLCLSQQLRMKGDYVLGGLFPLGEAEEAGLRSRTRPSSP
VCTRFSSNGLLWALAMKMAVEEINNKSDLLPGLRLGYDLFDTCSEPVVAMKPSLMFLAKA
GSRDIAAYCNYTQYQPRVLAVIGPHSSELAMVTGKFFSFFLMPQVSYGASMELLSARETF
PSFFRTVPSDRVQLTAAAELLQEFGWNWVAALGSDDEYGRQGLSIFSALAAARGICIAHE
GLVPLPRADDSRLGKVQDVLHQVNQSSVQVVLLFASVHAAHALFNYSISSRLSPKVWVAS
EAWLTSDLVMGLPGMAQMGTVLGFLQRGAQLHEFPQYVKTHLALATDPAFCSALGEREQG
LEEDVVGQRCPQCDCITLQNVSAGLNHHQTFSVYAAVYSVAQALHNTLQCNASGCPAQDP
VKPWQLLENMYNLTFHVGGLPLRFDSSGNVDMEYDLKLWVWQGSVPRLHDVGRFNGSLRT
ERLKIRWHTSDNQKPVSRCSRQCQEGQVRRVKGFHSCCYDCVDCEAGSYRQNPDDIACTF
CGQDEWSPERSTRCFRRRSRFLAWGEPAVLLLLLLLSLALGLVLAALGLFVHHRDSPLVQ
ASGGPLACFGLVCLGLVCLSVLLFPGQPSPARCLAQQPLSHLPLTGCLSTLFLQAAEIFV
ESELPLSWADRLSGCLRGPWAWLVVLLAMLVEVALCTWYLVAFPPEVVTDWHMLPTEALV
HCRTRSWVSFGLAHATNATLAFLCFLGTFLVRSQPGCYNRARGLTFAMLAYFITWVSFVP
LLANVQVVLRPAVQMGALLLCVLGILAAFHLPRCYLLMRQPGLNTPEFFLGGGPGDAQGQ
NDGNTGNQGKHE
```

**TAS1R1** receptor subunit, 841 aa

```
MLLCTARLVGLQLLISCCWAFACHSTESSPDFTLPGDYLLAGLFPLHSGCLQVRHRPEVT
LCDRSCSFNEHGYHLFQAMRLGVEEINNSTALLPNITLGYQLYDVCSDSANVYATLRVLS
LPGQHHIELQGDLLHYSPTVLAVIGPDSTNRAATTAALLSPFLVPMISYAASSETLSVKR
QYPSFLRTIPNDKYQVETMVLLLQKFGWTWISLVGSSDDYGQLGVQALENQATGQGICIA
FKDIMPFSAQVGDERMQCLMRHLAQAGATVVVVFSSRQLARVFFESVVLTNLTGKVWVAS
EAWALSRHITGVPGIQRIGMVLGVAIQKRAVPGLKAFEEAYARADKKAPRPCHKGSWCSS
NQLCRECQAFMAHTMPKLKAFSMSSAYNAYRAVYAVAHGLHQLLGCASGACSRGRVYPWQ
LLEQIHKVHFLLHKDTVAFNDNRDPLSSYNIIAWDWNGPKWTFTVLGSSTWSPVQLNINE
TKIQWHGKDNQVPKSVCSSDCLEGHQRVVTGFHHCCFECVPCGAGTFLNKSDLYRCQPCG
KEEWAPEGSQTCFPRTVVFLALREHTSWVLLAANTLLLLLLLGTAGLFAWHLDTPVVRSA
GGRLCFLMLGSLAAGSGSLYGFFGEPTRPACLLRQALFALGFTIFLSCLTVRSFQLIIIF
KFSTKVPTFYHAWVQNHGAGLFVMISSAAQLLICLTWLVVWTPLPAREYQRFPHLVMLEC
TETNSLGFILAFLYNGLLSISAFACSYLGKDLPENYNEAKCVTFSLLFNFVSWIAFFTTA
SVYDGKYLPAANMMAGLSSLSSGFGGYFLPKCYVILCRPDLNSTEHFQASIQDYTRRCGS
T
```

**Monellin (single-chain)** ligand, 94 aa

```
GEWEIIDIGPFTQNLGKFAVDEENKIGQYGRLTFNKVIRPCMKKTIYENEREIKGYEYQL
YVYASDKLFRADISEDYKTRGRKLLRFNGPVPPP
```

**Thaumatin** ligand, 207 aa

```
ATFEIVNRCSYTVWAAASKGDAALDAGGRQLNSGESWTINVEPGTKGGKIWARTDCYFDD
SGSGICKTGDCGGLLRCKRFGRPPTTLAEFSLNQYGKDYIDISNIKGFNVPMDFSPTTRG
CRGVRCAADIVGQCPAKLKAPGGGCNDACTVFQTSEYCCTTGKCGPTEYSRFFKRLCPDA
FSYVLDKPTTVTCPGSSNYRVTFCPTA
```

**Brazzein** ligand, 54 aa

```
QDKCKKVYENYPVSKCQLANQCNYDCKLDKHARSGECFYDEKRNLQCICDYCEY
```

**Gurmarin** ligand, 35 aa

```
QQCVKKDELCIPYYLDCCEPLECKKVNWWDHKCIG
```

**BPTI** ligand, 58 aa

```
RPDFCLEPPYTGPCKARIIRYFYNAKAGLCQTFVYGGCRAKRNNFKSAEDCMRTCGGA
```

**HEWL** ligand, 129 aa

```
KVFGRCELAAAMKRHGLDNYRGYSLGNWVCAAKFESNFNTQATNRNTDGSTDYGILQINS
RWWCNDGRTPGSRNLCNIPCSALLSSDITASVNCAKKIVSDGNGMNAWVAWRNRCKGTDV
QAWIRGCRL
```

**155C** ligand, 135 aa

```
QDGDAAKGEKEFNKCKACHMIQAPDGTDIIKGGKTGPNLYGVVGRKIASEEGFKYGEGIL
EVAEKNPDLTWTEADLIEYVTDPKPWLVKMTDDKGAKTKMTFKMGKNQADVVAFLAQNSP
DAGGDGEAAAEGESN
```

**1A0B** ligand, 125 aa

```
TTEENSKSEALLDIPMLEQYLELVGPKLITDGLAVFEKMMPGYVSVLESNLTAQDKKGIV
EEGHKIKGAAGSVGLRHLQQLGQQIQSPDLPAWEDNVGEWIEEMKEEWRHDVEVLKAWVA
KATKK
```

**1A0K** ligand, 131 aa

```
MSWQSYVDDHLMCDVEGNHLTAAAILGQDGSVWAQSAKFPQLKPQEIDGIKKDFEEPGFL
APTGLFLGGEKYMVIQGEQGAVIRGKKGPGGVTIKKTNQALVFGFYDEPMTGGQCNLVVE
RLGDYLIESEL
```

**1A2A** ligand, 122 aa

```
NLLQFNKMIKEETGKNAIPFYAFYGCYCGGGGNGKPKDGTDRCCFVHDCCYGRLVNCNTK
SDIYSYSLKEGYITCGKGTNCEEQICECDRVAAECFRRNLDTYNNGYMFYRDSKCTETSE
EC
```

**1A4V** ligand, 123 aa

```
KQFTKCELSQLLKDIDGYGGIALPELICTMFHTSGYDTQAIVENNESTEYGLFQISNKLW
CKSSQVPQSRNICDISCDKFLDDDITDDIMCAKKILDIKGIDYWLAHKALCTEKLEQWLC
EKL
```

**1A6F** ligand, 119 aa

```
MAHLKKRNRLKKNEDFQKVFKHGTSVANRQFVLYTLDQPENDELRVGLSVSKKIGNAVMR
NRIKRLIRQAFLEEKERLKEKDYIIIARKPASQLTYEETKKSLQHLFRKSSLYKKSSSK
```

**1A70** ligand, 97 aa

```
AAYKVTLVTPTGNVEFQCPDDVYILDAAEEEGIDLPYSCRAGSCSSCAGKLKTGSLNQDD
QSFLDDDQIDEGWVLTCAAYPVSDVTIETHKEEELTA
```

**1AAZ** ligand, 87 aa

```
MFKVYGYDSNIHKCVYCDNAKRLLTVKKQPFEFINIMPEKGVFDDEKIAELLTKLGRDTQ
IGLTMPQVFAPDGSHIGGFDQLREYFK
```

**1AFK** ligand, 124 aa

```
KETAAAKFERQHMDSSTSAASSSNYCNQMMKSRNLTKDRCKPVNTFVHESLADVQAVCSQ
KNVACKNGQTNCYQSYSTMSITDCRETGSSKYPNCAYKTTQANKHIIVACEGNPYVPVHF
DASV
```

**1AG6** ligand, 99 aa

```
VEVLLGGGDGSLAFLPGDFSVASGEEIVFKNNAGFPHNVVFDEDEIPSGVDAAKISMSEE
DLLNAPGETYKVTLTEKGTYKFYCSPHQGAGMVGKVTVN
```

**1AME** ligand, 67 aa

```
AANQASVVANQLIPINTALTLVMMRSEVVTPVGIPAEDIPRLVSMQVNRAVPLGTTLMPD
MVKGYAA
```

**1B2X** ligand, 110 aa

```
AQVINTFDGVADYLQTYHKLPDNYITKSEAQALGWVASKGNLADVAPGKSIGGDIFSNRE
GKLPGKSGRTWREADINYTSGFRNSDRILYSSDWLIYKTTDHYQTFTKIR
```

**1B8R** ligand, 108 aa

```
AFAGVLNDADIAAALEACKAADSFNHKAFFAKVGLTSKSADDVKKAFAIIDQDKSGFIEE
DELKLFLQNFKADARALTDGETKTFLKAGDSDGDGKIGVDEFTALVKA
```

**Supplementary Table 3 |** Accuracy of the predicted ligand folds against their experimental structures.

| Protein | Class | PDB | $C\alpha$ RMSD (Å) | $C\alpha$ matched | Excluded | Note |
| --- | --- | --- | ---: | ---: | --- | --- |
| Monellin (single-chain) | sweet protein | 1MOL | 0.291 | 85 of 94 | 1 N-terminal, 8 in flexible loops | |
| Thaumatin | sweet protein | 6E0D | 0.175 | 199 of 235 | 22 N-terminal, 8 C-terminal, 6 outliers | core only; disulfides preserved |
| Brazzein | sweet protein | 4HE7 | 0.329 | 44 of 53 | 9 outliers | X-ray reference; 0.942 Å against the NMR structure 2BRZ |
| Gurmarin (mature) | inhibitor | 1GUR | — | — | — | validated by disulfide topology: Cys3–Cys18, Cys10–Cys23, Cys17–Cys33 |
| Pro-gurmarin (87 aa) | inhibitor | 1GUR | 5.77 | 34 | — | precursor context; mature peptide used throughout |
| BPTI | control | 1FAN | 0.276 | 54 of 58 | 4 outliers | reference carries F45A; the predicted sequence is wild type |
| HEWL | control | 6LYZ | 0.215 | 119 of 129 | 10 in flexible loops and termini | disulfides preserved |

Each ligand was predicted alone and superposed on the corresponding experimental structure by iterative $C\alpha$ alignment with outlier rejection. RMSD, $C\alpha$ root-mean-square deviation after superposition; $C\alpha$ matched, atoms retained in the final cycle, of the total aligned; Excluded, the residues removed and why. Gurmarin is a 35-residue disulfide-rich peptide, a size at which backbone RMSD is uninformative, so it was assessed instead by disulfide connectivity. Predicting the 87-residue precursor placed the mature segment incorrectly, so the mature peptide was used in all work reported here. For brazzein, the choice of reference matters because NMR coordinate uncertainty is larger than for a crystal structure: the same prediction gives 0.942 Å against the NMR structure 2BRZ and 0.329 Å against the crystal structure 4HE7, which has the identical sequence, and the crystal comparison is reported here. The BPTI reference 1FAN carries an F45A substitution not present in the predicted sequence. Green shading, sweet proteins; purple shading, gurmarin, which suppresses sweet responses in rodents but not in humans.

**Supplementary Table 4 |** Distribution of predicted receptor contacts for the three sweet proteins and gurmarin.

| Receptor region | Contact share (%) | Residues contacted | Residues in ≥50% of samples | Highest frequency | Strongest residue |
| --- | ---: | ---: | ---: | ---: | ---: |
| **Monellin — 35 residues contacted in total, 20 in at least half of samples** | | | | | |
| TAS1R2 VFT, sucralose pocket | 0.0 | 0 | 0 | — | — |
| TAS1R2 VFT, outside pocket | 39.3 | 10 | 8 | 1.00 | TAS1R2 205 |
| TAS1R2 CRD | 28.3 | 8 | 6 | 1.00 | TAS1R2 495 |
| TAS1R2 7TM | 0.0 | 0 | 0 | — | — |
| TAS1R3 VFT | 2.8 | 3 | 0 | 0.47 | TAS1R3 232 |
| TAS1R3 CRD | 29.6 | 14 | 6 | 0.93 | TAS1R3 536 |
| TAS1R3 7TM | 0.0 | 0 | 0 | — | — |
| **Thaumatin — 164 residues contacted in total, 0 in at least half of samples** | | | | | |
| TAS1R2 VFT, sucralose pocket | 1.2 | 4 | 0 | 0.07 | TAS1R2 42 |
| TAS1R2 VFT, outside pocket | 23.4 | 51 | 0 | 0.27 | TAS1R2 262 |
| TAS1R2 CRD | 45.4 | 52 | 0 | 0.40 | TAS1R2 539 |
| TAS1R2 7TM | 5.2 | 10 | 0 | 0.27 | TAS1R2 714 |
| TAS1R3 VFT | 6.7 | 21 | 0 | 0.13 | TAS1R3 264 |
| TAS1R3 CRD | 17.9 | 25 | 0 | 0.33 | TAS1R3 536 |
| TAS1R3 7TM | 0.3 | 1 | 0 | 0.07 | TAS1R3 712 |
| **Brazzein — 156 residues contacted in total, 0 in at least half of samples** | | | | | |
| TAS1R2 VFT, sucralose pocket | 0.4 | 1 | 0 | 0.07 | TAS1R2 64 |
| TAS1R2 VFT, outside pocket | 20.1 | 40 | 0 | 0.20 | TAS1R2 231 |
| TAS1R2 CRD | 23.5 | 31 | 0 | 0.27 | TAS1R2 530 |
| TAS1R2 7TM | 13.3 | 23 | 0 | 0.27 | TAS1R2 714 |
| TAS1R3 VFT | 17.4 | 22 | 0 | 0.27 | TAS1R3 265 |
| TAS1R3 CRD | 19.3 | 29 | 0 | 0.33 | TAS1R3 514 |
| TAS1R3 7TM | 6.1 | 10 | 0 | 0.27 | TAS1R3 712 |
| **Gurmarin — 77 residues contacted in total, 2 in at least half of samples** | | | | | |
| TAS1R2 VFT, sucralose pocket | 0.0 | 0 | 0 | — | — |
| TAS1R2 VFT, outside pocket | 3.8 | 7 | 0 | 0.07 | TAS1R2 234 |
| TAS1R2 CRD | 26.7 | 19 | 2 | 0.60 | TAS1R2 553 |
| TAS1R2 7TM | 55.6 | 40 | 0 | 0.47 | TAS1R2 706 |

| Receptor region | Contact share (%) | Residues contacted | Residues in ≥50% of samples | Highest frequency | Strongest residue |
| --- | ---: | ---: | ---: | ---: | ---: |
| TAS1R3 VFT | 1.1 | 2 | 0 | 0.07 | TAS1R3 231 |
| TAS1R3 CRD | 0.0 | 0 | 0 | — | — |
| TAS1R3 7TM | 12.8 | 9 | 0 | 0.27 | TAS1R3 663 |

Contacts are counted when any heavy atom of the ligand lies within 4 Å of a receptor residue. Contact share is the frequency-weighted proportion of each ligand’s total contacts, so the regions sum to 100% for each ligand; it describes where contacts fall and does not measure interface area. Residues contacted counts every residue reached in at least one sample, including single occurrences, and is therefore large for ligands whose pose varies between samples. The sucralose pocket is defined as TAS1R2 residues within 10 Å of the sweetener in the sucralose-bound structure (PDB 9UTB). Domain boundaries: TAS1R2 VFT 23–491, CRD 492–562, 7TM 563–839; TAS1R3 VFT 20–495, CRD 496–565, 7TM 566–831. Both subunits carry residues of the same number, so chain is stated throughout. $n = 15$ samples for every ligand. Green shading, sweet proteins; purple shading, gurmarin, which suppresses sweet responses in rodents but not in humans.
